# Tracking public perspective towards reintroduced brown bears over time and space: a case of quantifying irregular survey data

**DOI:** 10.64898/2026.12.14.774028

**Authors:** Sydney R. Stephens, Andrea Corradini, Darragh Hare, Luca Pedrotti, Marco Salvatori, Giulia Bombieri, Natalia Bragalanti, Claudio Groff, Nina Gandl, Sybille Klenzendorf, Alexandra Zimmerman, Francesca Cagnacci

## Abstract

1. Large carnivore recovery depends on public perspectives, yet the human-dimensions data spanning recovery are rare and seldom comparable. Long-term records are typically assembled from surveys with reworded items, changing response scales and inconsistent documentation. Comparing single items or sum scores across such surveys confounds changes in perspectives with changes in what is being measured.
2. We present a workflow that borrows established methods from psychometrics and epidemiology to estimate a latent construct from irregular, inherited survey data while accounting for uncertainty. Graded response models (GRMs) weight items by how strongly they discriminate. Differential item functioning (DIF) testing with concurrent calibration places partly overlapping questionnaires on a common scale. BYM2 spatial models separate structured spatial variation from small-area noise. Latent regression estimates drivers.
3. We applied the workflow to three surveys of residents of Trentino, Italian Alps, spanning the reintroduction of brown bears (Ursus arctos): 1997 (before release; N = 1,511), 2003 (one year after the last release; N = 2,000) and 2024 (22 years later; N = 1,200). To our knowledge, this is the first perspective analysis on a reintroduced population using pseudo-standardized surveys over this timescale (27 years).
4. In the reintroduction area, negativity for bear presence fell by 2.22 SD between 1997 and 2024, in two declines of similar size (-1.04 1997 to 2003, -1.18 2003 to 2024), while its distribution narrowed (SD 1.53 to 0.79), indicating convergence rather than polarization. Areas where bears were rare in the province showed similar patterns. Items themselves shifted: worry about bears became a typical rather than an extreme response, and support for public spending on bears no longer distinguished respondents. Between-municipality variation was small (ICC 0.03-0.08), weakly structured in space, and unrelated to bear density. The explanatory power of demographics disappeared over time, whereas perceived damage was the most consistent driver across all surveys. Perceived damage nonetheless rose province-wide, largely decoupled from confirmed damage claims.
5. Increasingly negative perspectives in Trentino reflect province-wide perceptions more than local exposure to bears, which suggests that outreach should address perceived costs and the acceptability of impacts as well as material damage. More broadly, the workflow allows irregular legacy and third-party survey data to be used for long-term human-wildlife monitoring. For future surveys, we recommend repeating anchor items verbatim across waves and measuring at the finest spatial scale possible.

## INTRODUCTION

Large carnivores (LC), after substantial decline and extirpation throughout Europe in the 18th and 19th centuries due to direct persecution, habitat loss, and prey depletion, have been increasingly recovering over the last 50 years (Chapron et al. 2014), with roughly ⅓ of mainland Europe now hosting at least one species (Kaczensky et al. 2024). While socio-economic changes have led to land being abandoned, which has created more habitat for LC and their wild prey (Cimatti et al. 2021), the protective legislation and direct recovery efforts following supportive public opinion has also been an important part in this success (Chapron et al. 2014; Cimatti et al. 2021; Passoni et al. 2024). While wolves (*Canis lupus*) naturally recovered, for lynx (*Lynx lynx*) and the brown bear (*Ursus arctos*) , recovery success has been mixed and often followed direct human intervention. Bear recovery has occurred through both natural recolonization, such as in the Cantabrians (Díaz-Fernández et al. 2023), and through direct reintroduction or reinforcement efforts such in the Pyrenees (Vanpé et al. 2022) and the Italian Alps (Salvatori et al. 2026). In contrast, other bear reintroductions such as to the Austrian Alps, have failed due to persistent poaching on the small founding group (Kaczensky et al. 2011), which may similarly be the reason for restriction on northern expansion from the Dinaric-Pindos population (Kaczensky et al. 2011). These regional differences in long-term recovery of bears highlight how acute local human behaviors interact with wildlife success.With LC movements being wide-ranging, often crossing many geopolitical boundaries, human support of a species may set the limit on its recovery and expansion (Bruskotter & Wilson 2014; Treves & Bruskotter 2014). This furthers prompts for investigations into what drives LC-positive behaviors in communities, both for wildlife research that increasingly moves to include human perspectives, rather than human footprint alone, as a variable in suitability of a landscape for wildlife (Behr et al. 2017, Mayer et al. 2023, Lham et al. 2026) - and for outreach and policy efforts that aim to increase coexistence between humans and LCs through reducing conflict or increasing positive attitudes towards a species.

In order to measure meaningful human perspectives, we have to define the construct that is most relevant to the context. Many terms have been used interchangeably with overlap in attempt to measure general proxies for human behaviors that will affect LC (e.g. poaching or direct harm, or indirect behaviors such as voting against protective measures, refusing coexistence strategies, etc.). Bruskotter et al. (2012) consider that human perspectives relate to a continuum of behaviors from negative/positive impact and inactivity (Bruskotter et al. 2012).

More recent literature stresses the differences in attitudes toward a species with the acceptability of its impacts (Brenner & Metcalf 2020; Metcalf et al. 2025). Brenner & Metcalf (2020) reserve ’tolerance’ for one combination of the two: accepting wildlife, or wildlife behavior, that one dislikes. In practice, however, attitudes and acceptability tend to move together. For example, in a Montana survey of grizzly bears, 24% of respondents were classed as advocates, 22% as opposed and 55% as conditionally supportive, with fewer than 1% falling into the ’tolerate’ quadrant (Metcalf et al. 2025). While advocacy may be the preferred standpoint of constituents by wildlife conservationists, conditional support may still be compatible with coexistence. Where attitudes and acceptability are strongly correlated, they can be summarized through latent variables that move them in tandem. Methods from the social sciences that address these issues are used in human dimensions of wildlife (HDW) research (e.g. Delie et al. 2022), and their potential is growing (Metcalf et al. 2025), but they are applied inconsistently (Bruskotter et al. 2015; Whitehouse-Tedd et al. 2021).

Reintroductions are planned against the conditions at the time and judged decades later where it is difficult to maintain consistent study design over a changing context, let alone standardization of items for optimized statistical testing as the field continues to develop. Despite best efforts, most long-term human-dimension data come with irregularities that tend to violate assumptions of standard psychometric testing frameworks for comparisons. Researchers may inherit legacy data from old, or third-party sources, where reworded items, changes in response options, new items relevant to new events, or lost documentation all muddy direct comparability. This mirrors ecological research considerations of occupancy versus detection, where changes in protocol are not separable from a change in state unless the observation process itself is part of the modelling framework (MacKenzie et al. 2002). Thus, common simplifications of assessing survey data temporally often conflate changes in an attitude with changes in the process of observing it (either through the question itself or the context in which its being asked), and spatially through missing autocorrelation and small-area sampling.

Other fields within the social science and epidemiology have partly solved some of these issues with calibrating only partially-overlapping instruments (test equating: Kolen & Brennan 2014; ex-post survey harmonization: Dubrow & Tomescu-Dubrow 2016), noisy data mapping (Besag et al. 1991), and measurement of a latent constructs that quantify item (question) discrimination *and* variable probabilities of specific answers (Graded Response Models; Samejima 1969, Zein & Akhtar 2025) that have rarely been combined with spatiotemporal data in HDW and offer great potential. We present a basic overview of the potential for integrating these methodologies to HDW, particularly to surveys with spatial and temporal variation, and a desire to capture the underlying construct that moves attitude and acceptance together. We do this with a baseline use of Graded Response Models (GRMs), which can be assessed temporally or between-groups via calibration (using Differential Item Functioning testing), and spatially (with BYM2 models (Riebler et al. 2016).

We apply this to our case study on human perspective towards the reintroduced brown bear population in the Central Italian Alps. With the last recorded birth occurring in 1989, the native bear population’s range had shrunk to a historic low by the time of the reintroduction, leaving it functionally extinct with only 3-5 aging individuals remaining. Between 1999-2002, 10 adult bears were thus relocated from Slovenia through a EU co-funded project (‘Life Ursus’, LIFE96 NAT/IT/003152), and through a slow but steady recovery, in 2026 the population sits at 118 [99, 141] individuals (Salvatori et al. 2026). One of the initial aims of the reintroduction was to aid in genetic connectivity with the Dinaric-Pindos population in the east, with potential expansion elsewhere. During this time, the female permanent range has grown 137% (Salvatori et al. 2026), yet it hasn’t expanded beyond the population core range. On the other hand, roaming males, who predominately drive connectivity, mostly returned to the region (44.4%), died (27.8%), or are still roaming with unknown fate (22.2%), with only 2 confirmed emigrations, and no confirmed immigrations (Groff et al. 2023). With the recovery, human-bear conflicts arose, becoming a prominent topic in public discourse. Complete survey data associated by municipality exists for 1997 (before reintroductions), 2003 (1 year after completion), 2011 (9 years after reintroduction, though only summary data are still available) and 2024 (22 years after reintroduction, and 1 year after the first human-fatality after a bear encounter). During this time, single-survey-item assessment of a question between 1997 and 2011 surveys reports a fall from 70% to 30% in acceptance (Passoni et al. 2024). This followed an opposite trend against some measures of overall acceptance in Europe at the time (Dressel et al. 2014), though in line with other research where most European countries do not support growing bear populations (Chapron et al. 2026). With such a sharp decline in public perspective, and confirmed/suspected poaching cases in the province (Groff et al. 2025), the need for understanding human acceptance and attitudes towards bears is apparent. We attempt to measure the latent construct that moves these, which we call “perspectives” henceforth.

Following the observed decline in human perspective, we test two main hypotheses: (H1) human perspectives are shaped by localized gradients of conflict and historical coexistence, leading to the predictions that (i) perspectives are uniformly distributed in 1997 and 2003 before and just after the reintroduction, and (ii) spatially structured across the study area in 2024 with more negative perspectives concentrated in areas of high human–bear conflict, and more positive perspectives persisting within the historical population core area; (H2) individual perspectives are driven by perceived risk, direct conflict exposure, and socio-demographic background, leading to the prediction that perspectives are negatively associated with perceived bear abundance, damages, and vicarious experience of human–bear incidents, while being more positive among younger, urban, and more highly educated respondents. To our knowledge, this is the first perspective analysis on a reintroduced population using pseudo-standardized surveys over this timescale (27 years).

## METHODS

### 1. Overview and Case Study

We present a workflow for quantifying human dimensions of wildlife data (Figure 1) that is particularly relevant to irregular survey data (e.g. differences in question wording or meaning) across groups where data collection is unable to be redone (e.g. past surveys capturing specific time periods’ sentiment) but inference from that data is still valuable. Here, we show that the application of Graded Response Model (GRM; Samejima 1969), an Item Response Theory (IRT) model, can improve interpretation of robust survey designs as well and encourage users to follow the tutorial laid out in Zein and Akhtar 2025. The general workflow follows that an index to measure the latent variable (θ) is created and calibrated with a GRM (A), groups are linked to a common scale with invariant anchor items (B), spatial structure of the latent variable is quantified and smoothed by a spatial random-effects model (BYM2; Riebler et al. 2016)) (C), and drivers of the latent variable are assessed and compared only after accounting for these (D), if necessary.

**Figure 1.**
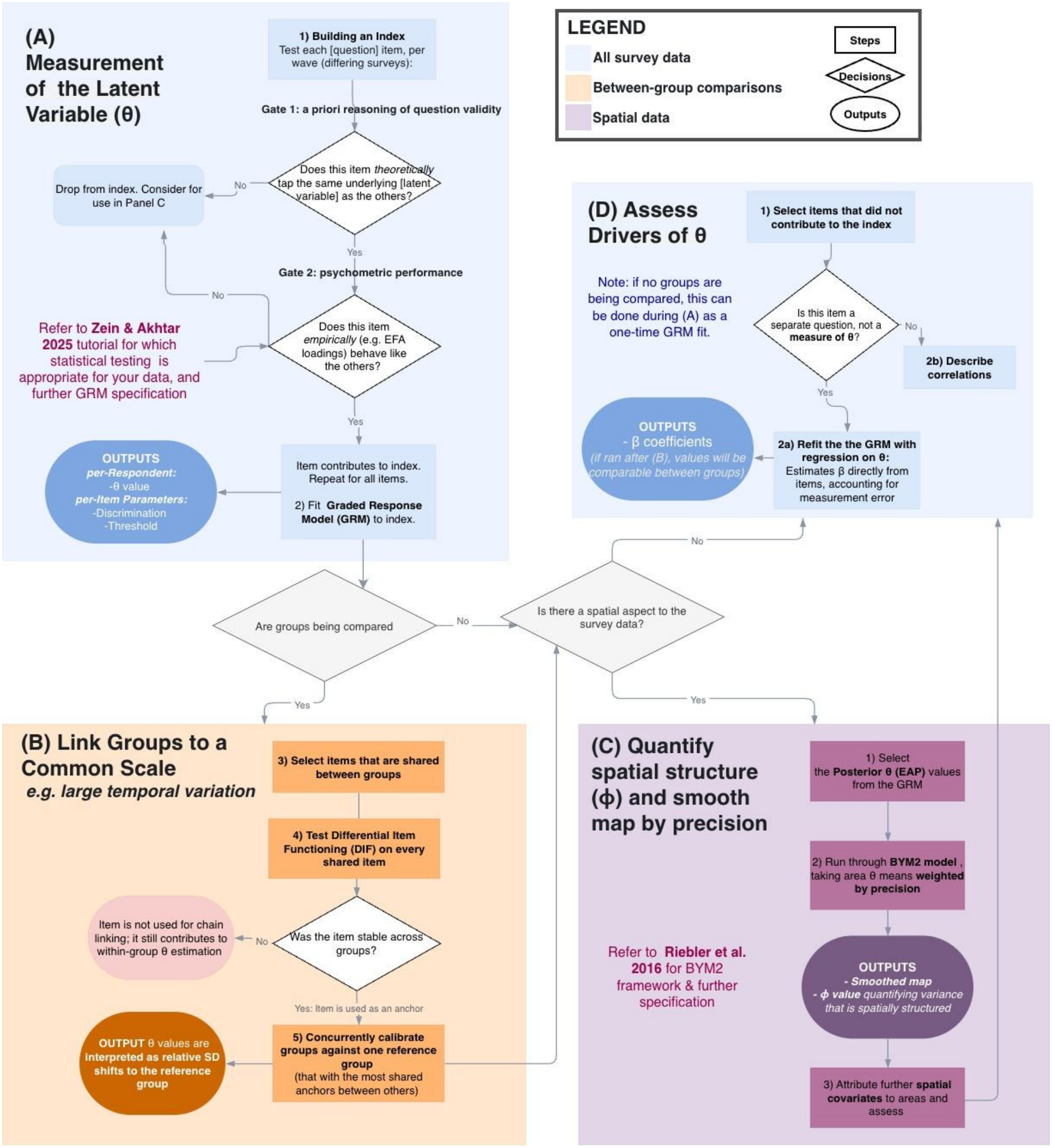
Schematic of working with spatiotemporal human dimensions of wildlife data in GRMs.

**Figure 2.**
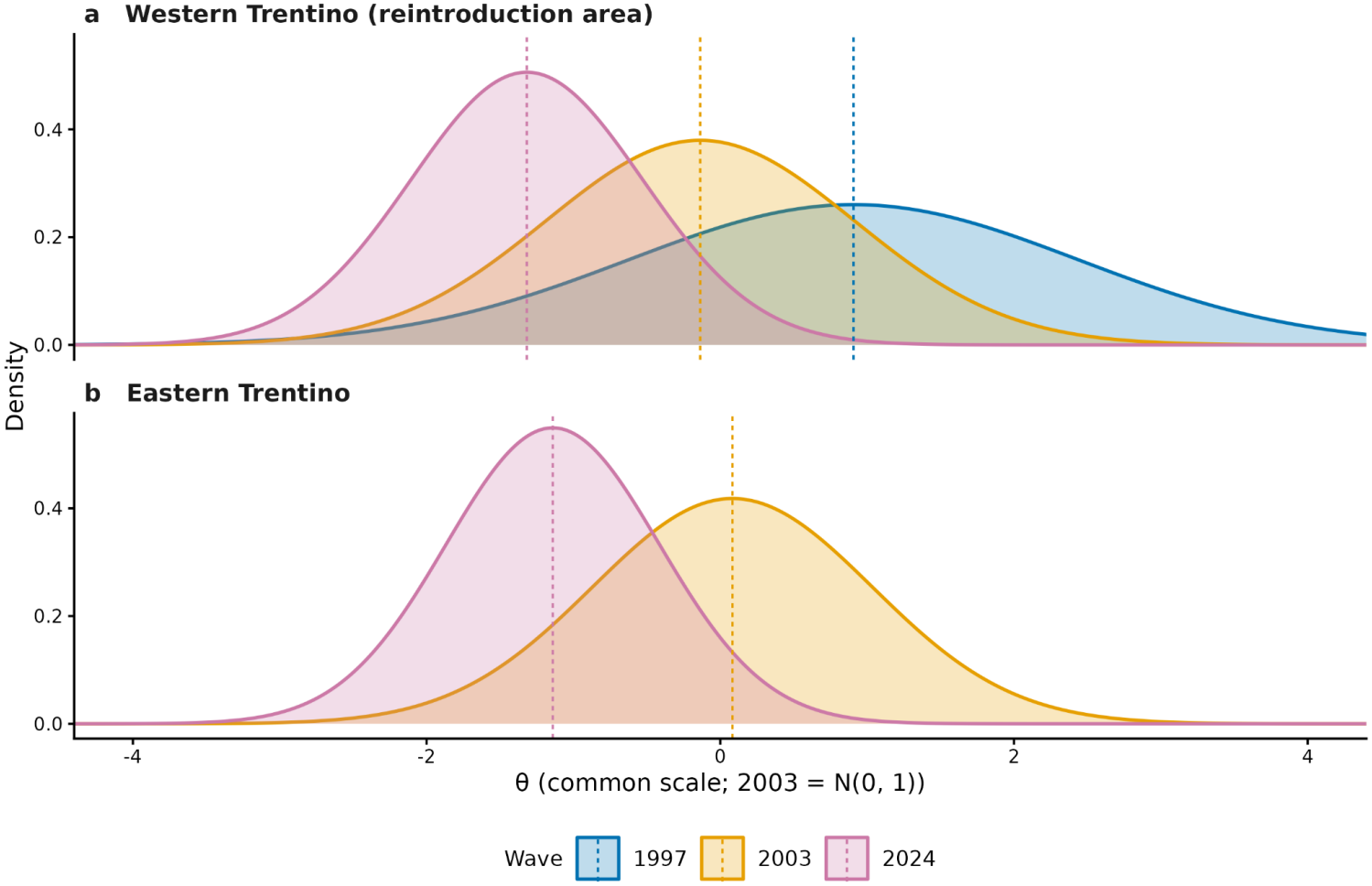
Estimated distributions of perspectives toward brown bears on the common latent scale (θ). (a) shows western Trentino, the reintroduction area, in 1997, 2003 and 2024, and (b) shows eastern Trentino in 2003 and 2024 (not surveyed in 1997). Higher θ indicates more positive perspectives. Curves are normal latent distributions estimated for each year and region by the jointly calibrated GRM, with item parameters held at their linked values; dashed lines mark the means. The scale is anchored to the 2003 province-wide distribution (mean 0, SD 1): one unit equals one 2003 standard deviation.

#### 1.1 Applications to perspectives on brown bears

We applied this workflow to a case study on shifting perspectives over time towards a reintroduced brown bear population in Trento province (commonly referred to as Trentino), of the central-eastern Italian Alps. Surveys were commissioned by the Autonomous Province of Trento and conducted by DOXA using a stratified random sampling (by age, sex, and municipality quotas determined against national census data by ISTAT) using computer-assisted telephone interviews (CATI). Surveys were conducted in 1997 (N = 1,511), 2003 (N = 2,000), and 2024 (N = 1,200). Geographic coverage varied: the whole of Trentino (and nothing beyond it) was surveyed in 2003 and 2024, while only the western half of Trentino (the reintroduction area) along with neighboring municipalities of other provinces (Brescia, Bolzano, Sondrio, and Verona) was surveyed in 1997. We therefore completed our analysis in 2 tracks:

- **Track A.** Analysis of temporal perspectives in all 3 periods across western Trentino only (n = 769, 769, and 487 respectively) (H1). This track was also used to assess changes in spatial drivers
- **Track B.** Province-wide spatial perspective patterns in 2003 and 2024 (full sample). Following several merges of municipalities in 2010-2020, we assigned each municipality to its 2024-equivalent (Supplemental Table 1)

##### 1.1.1 Data Homogenization

Survey questions and responses were translated from Italian to English and grouped by similarity across years, with some margin for differences in before/after reintroduction dynamics in question wording. All responses were re-coded directionally so that higher values indicate a more positive perspective view of bears. Additionally, response scales differed across questions (3-option to 6-option) and were not always set on a Likert-scale; thus some questions were recoded so that response options were seated from ‘very negative’ (1) or ‘negative’ (2) to ‘positive’ (4) and ‘very positive’ (5) with neutral answers centered (3).

Response of “I don’t know” (DK) or “other answer,” along with missing answers, were coded as missing (NA) for all items where a substantive neutral or midpoint response category was offered, following established survey methodology (Krosnick, 2002; Schuman and Presser, 1981). A sensitivity analysis was conducted between setting this as a mid-point and NA: mean perspective estimates differed by less than 0.03 across years under both treatments- DK handling was therefore immaterial for these items (Supplemental Material 2) .

### 2. Measuring the Latent Variable

Many aspects of social data are multifaceted and not well measured from one variable; thus surveys are often composed of many items (questions) that aim to capture aspects of an underlying latent variable such as “perspective.” We build an index only where an item “passes” as contributing to latent variable estimation through two qualifying gates:

***Gate 1 (Theoretical)*:** Candidate items are chosen a priori (by survey design, or selected from inherited data) by considering whether it plausibly reflects the latent construct (e.g. reasoning about what a positive perspective means). Expert review assists in guarding against items that may measure a related but different underlying construct.

***Gate 2 (Empirical):*** Using psychometric test statistics, latent construct dimensionality and item contributions are quantified. We again encourage users to refer to general psychometric standard, or Zein & Akhtar 2025’s tutorial, for consideration of when parallel analysis, confirmatory factor analysis (CFA), or exploratory factor analysis (EFA) are appropriate.

Excluded items do not need to be discarded entirely, and can instead be used for predictors, or in descriptive correlations with the final latent construct. Retained items are then calibrated with the GRM, fit by marginal maximum likelihood (R package *mirt* (Chalmers 2012). For each item, the GRM estimates: ***discrimination (a)*** - how much an item separates respondents with differing θ, and ***thresholds (b)*** - the θ at which a respondent becomes more likely to choose a higher response category. The GRM models the probability of each response category as a function of θ, so respondents with the same θ can still give different answers.

Unlike a summed score, the GRM thus weights items by how informative they are, and reflects non-even incremental increases from ordinal response scales (e.g. ‘very’, ‘somewhat,’ and ‘neutral’ are not equally separated from each other, and thresholds reflect and quantify this).

Ordinal factor analysis and the GRM are equivalent parameterisations of the same model (Takane & de Leeuw 1987); however, the IRT framework estimates from full response patterns, accounts for absent-by-design items, and expresses precision and thresholds (b) on the θ scale, which concurrent calibration (group linking; Panel B) requires. It also shows where estimates of θ are precise along its scale, and using threshold shifts to interpret changes across groups can allow greater inference on how a respondent’s relationship to an item changes over context. This flexibility is advantageous to human dimensions of wildlife data where people of the same general attitude towards animals may give different responses for various reasons and measurement often occurs across time/group differences that are better interpreted in reference to each other. Most uses of GRM are at population-level descriptions, but the GRM also yields each respondent’s estimated θ (the expected a posteriori, EAP, estimate) with a standard error; for use only where a per-person score is required (e.g. Panel C), because EAP estimates are shrunk toward the group mean (Bock & Mislevy 1982).

#### 2.1 Trentino Index

Ten total candidate items were selected for testing after expert review of the surveys (Table 1). Each year’s items were assessed separately. We computed polychoric correlations, better suited for ordinal data (Olsson 1979), which served as input to the subsequent analyses. Parallel analysis (Horn 1965) suggested one interpretable factor for all years [SM3]. Factor loadings were assessed with EFA and any item below a loading of 0.30 (i.e. items ‘safety’ and ‘punish’) was dropped from the index for that year [SM4].

**Table 1.** Table of 10 expert-selected items for building a perspective index for GRM from the inherited Trentino 1997/2003/2024 surveys.

|  | **1997** | **2003** | **2024** | **Original Response Options** | **Recoded Values** |
|---|---|---|---|---|---|
| **pop. change** | D3_4) In your opinion should the number of BEARS (from 6) increase/decrease? | D3_4) In your opinion should the number of BEARS (from 12) increase/decrease? |  | 1 increase a lot, 2, increase a bit, 3 neither/or, 4 decrease a bit, 5 decrease a lot, 6 I don't know | 1>5, 2>4, 3>3, 4>2, 5>1, 6>NA |
| **release** | D13) Experts are studying the possibility of releasing some brown bears in suitable areas of its range, taking them from regions where they are much more numerous. Are you for or against this idea? |  |  | 1997: 1 very favorable, 2 rather favorable, 3 against, 4 very against, 5 I don't know/it depends | 1997: 1>5, 2>4, 3>2, 4>1, 5>NA |
| **welcome** |  | D12) How much is the presence of the bear in Trentino welcome? | vd6) How much is the presence of bears in Trentino welcome? | **2003:** 1 very welcome, 2 welcome enough, 3 only a little bit welcome, 4 not at all, 5 I don't know/it depends ------- **2024:**1 a lot, 2 enough, 3 a little bit, 4 not at all, 5 I don't know/it depends | **2003 & 2024:** 1>5, 2>4, 3>3, 4>1, 5>NA |
| **safety** | D14) If some bears were released in an area close to where you live, would you go for a walk more often or less than usual? | D13) If some bears were released in an area close to where you live, would you go for a walk more often or less than usual? |  | 1 more often, 2 less often, 3 the same amount, 4 not at all, 5 I don't know | 1>5, 2>2, 3>3, 4>1, 5>NA |
| **worry** |  | D16A) In recent years, did you feel personally worried about the presence of the bear in Trentino? How many times? | vd14) In recent years, have you felt personally worried about the presence of the bear in Trentino? If so, how many times? | 1 yes often, 2 yes sometimes, 3 yes once, 4 no never | 1>1, 2>2, 3>3, 4>5 |
| **spending** |  | D15) Are you in favour of the public administration supporting the costs necessary for the conservation of bears in Trentino (such as costs for prevention and compensation for any damage, for the control/monitoring of bears, etc.) | vd24) Are you in favour of the public administration supporting the costs necessary for the management of bears in Trentino (such as costs for prevention and compensation for any damage, for the control/monitoring of bears, etc.)? | 1 in favor, 2 opposed, 3 I don't know/it depends | 1>5, 2>1, 3>NA |
| **referendum** | D17A) In conclusion, if you were to vote in a referendum, to decide whether some brown bears can be released in her area, would you vote for or against? | D17A) In conclusion, if you were to vote in a referendum, to decide whether brown bears can stay in Trentino,would you vote in favor or against? |  | 1 in favor, 2 against, 3 obstain/do nothing, 4 I don't know/it depends | 1>5, 2>1, 3>3, 4>NA |
| **ursus** |  | D19) 10 bears were introduced from Slovenia, which have added to the small surviving nucleus. What is your judgment on this project? | vd3) With the Life Ursus project, 9 bears of Slovenia have been introduced, which added to the small surviving nucleus. What is your judgment on this project? | **2003:** 0 I don't know, 1 very positive, 2 positive, 3 neither, 4 negative, 5 very negative ------------ **2024:** 1 very positive, 2 somewhat positive, 3 neutral, 4 somewhat negative, 5 very negative, 6 I don't know | **2003:** 0>NA, 1>5, 2>4, 3>3, 4>2, 5>1 **2024:** 1>5, 2>4, 3>3, 4>2, 5>1, 6>NA |
| **punish** | D18) In your opinion, if someone kills a bear should they be punished severely? | D20) In your opinion, if someone kills a bear should they be punished severely? |  | **1997:** 1 yes always, 2 yes with exceptions of self/property defense, 3 never, 4 I don't know, 5 other answer ------ **2003:** 1 yes always, 2 or 3 yes except in dense of self or property, 4 no, 5 I don't know, 6 other | **1997:** 1>5, 2>3, 3>1, 4>NA, 5>NA **2003:** 1>5, 2>3, 3>3, 4>1, 5>NA, 6>NA |
| **removal** |  |  | vd23) The current provincial law provides that the President of the Province of Trento may have the demolition of problematic bears, according to European legislation. Did you know this?. What do you think of this law? Would you say that you are... | 1 Very favorable, 2 Somewhat favorable, 3 Not very favorable, 4 Not at all favorable, 5 I don't know | 1>1, 2>2, 3>4, 4>5, 5>NA |

### 3. Linking Groups to a Common Scale

As the latent variable θ has no natural universal units and is meant to be interpreted relative to the population; GRMs fix the latent distribution at mean 0, SD 1. Alone this is interpretable, but when comparing groups (e.g. years, distinct regions) this becomes problematic as these distributions are centered on themselves, where the same θ from different groups represent a different “universal” θ. Temporal variations, especially when large, create more need for group comparison rather than using year as an effect as the item’s meaning itself may have changed over time/context. Thus groups need to be interpreted on a common scale (Panel B) through linking methods from educational test equating (Kolen & Brennan 2014), which place different survey forms on one scale through shared anchor items. We use concurrent calibration, fitting all groups in one multiple-group model with anchor parameters constrained equal (Kim & Cohen 2002).

Shared items should be identified as having equivalent wording and response options.

The shared items should then undergo testing for Differential Item Functioning (DIF), which compares how respondents from different groups with the same θ answer the item. When DIF is present, the item’s meaning or difficulty has likely changed context. Items with the smallest DIF can then become anchors across groups, where their parameters are held equal and define the shared scale. Items with clear DIF are freed: they inform θ within their own group but are not used for linking. These items are informative in their own right, as indicators of how a question’s meaning moved. At least 2 anchor items are recommended for concurrent calibration. The group that shares the most anchors with others can be used as a reference group, where all groups are calibrated jointly against its mean (0) and SD (1). Group means and variances can then be read as SD shifts from the reference group.

#### 3.1 Trentino Concurrent Calibration

We use likelihood-ratio tests from a fully constrained multiple-group model, freeing each item one at a time. Because large samples make small differences significant, we judge magnitude by χ^2^/df rather than p-values alone. 2003 was selected as the reference group having the most shared items between 1997 and 2024, which shared none with each other. All shared items exhibited DIF at these sample sizes, we selected DIF with the lowest values for descriptive purposes. Between 1997 & 2003 only two items were shared and thus 1997 estimates are the least certain. Between 2003 & 2024 all four shared items showed DIF; we retained ‘welcome’ (χ^2^/df = 21.1) and ‘ursus’ (27.6) as anchors for differing the least, and allowed ‘worry’ (81.9) and ‘spending’ (196.5) to be freed. Subgroup means and variances (Track A; west and east in Track B) were estimated with all item parameters fixed at their linked values, after confirming no regional DIF on anchor items.

### 4. Spatial Structure

Survey data is often collected with spatial aspects for the intention of mapping and attributing spatial characteristics to the respondents. However, survey respondents are often clustered in municipalities of very different sizes, so many areas hold few respondents and their means are noisy. We therefore propose borrowing from spatial epidemiology who also interact with similar problems of noisy rates in small areas, by using BYM2 models (Riebler et al. 2016). These produce smoothed maps that scale relative to neighbors and overall means in proportion to area’s precision. It additionally splits spatial per-area variation into spatially-structured (neighbors resembling each other) and unstructured (area-specific noise). The mixing parameter φ is the spatially structured share. Higher φ indicates θ that cluster geographically, consistent with (but not proof of) contagion. Under the social contagion theory (Christakis & Fowler 2013), latent variables such as negative perspectives may not only arise from common experiences but ‘spread’ between neighbors through interactions. While the model cannot necessarily tell these apart, it can be a useful starting point in more targeted efforts to do so.

BYM2 requires a score per-person, so each respondent’s EAP estimate of θ should be used. Area means are weighted by precision (n / mean SE^2^ + 0.01) so that areas with more respondents and better-measured scores carry more weight, though EAP shrinkage can slightly under-contrast areas. Spatially-structured variance (φ) should be reported alongside intraclass correlations (ICC) which shows how much total variation lies between areas to begin with.

Following this, other spatial layers (e.g. wildlife density, event occurrences) can be summarized per area and correlated with θ.

#### 4.1 Trentino: Track B

Areas were designated to 2024 municipality boundaries. We fitted BYM2 models in R-INLA (Rue, Martino & Chopin 2009; Lindgren & Rue 2015) using penalized-complexity priors (Simpson et al. 2017) that favor little area-level variation unless supposed by the data (P(SD > 1) = 0.01 for the area effect and P(φ < 0.5) = 2/3), and scaled intrinsic conditional autoregressive (ICAR) component per Riebler et al. 2016’s default recommendations. Neighbors were considered municipalities sharing any boundary (queen-contiguity adjacency), isolated comuni were not present in our data. We also mapped the indexed survey item ‘perception of damages’ across the province using this same method.

We used bear density estimates per year from Salvatori et al. 2026 (2003 and 2025), which we correlated with BYM2 perspectives, perception of bear abundance, and perceived bear-caused damage. Each test was run on municipalities that overlapped bear-density areas only, and again on the full province (where density was sometimes zero) to test whether restricting to the bear range limited the association. We also report the probability of direction (pd; Makowski et al. 2019), the posterior probability that a coefficient has the sign of its median. We also mapped confirmed (mostly via genetic testing) bear-caused damage claims from the Autonomous Province of Trento (2001-2003 claims for 2003, 2022-2024 claims for 2024) as Gaussian kernel densities per 100 km^2^ which we correlated with perceived damages by bears.

### 5. Drivers of the Latent Variable

When testing predictors of the latent variable, items must be selected carefully as separate from the concept itself. For example, items that were selected for the index (“gate 1”) but did not pass psychometric statistical testing (“gate 2”) should not be included in a regression model; these can instead be used for descriptive correlations. Examples of typically separate predictors can be demographics (e.g. age, sex, education), or personal experiences. Caution should be exercised when selecting other perception-based items as predictor variables, where some perceptions (e.g. belief of how much a poacher should be punished [‘punish’]) while they may not be directly measure the θ of interest, but instead underlying (e.g. judicial) belief systems- in the context of the study species, they interact with an additional underlying latent construct that moves both (e.g. support for the animal, and animal-related judicial beliefs, are both moved by an underlying latent construct such as ‘love for animals’). This is considered constitutive correlation, where using it as a predictor would be partly circular (Podsakoff et al. 2003); these items should not enter a regression model but can instead be used for correlative descriptions. Candidate predictors should be screened for collinearity via variance inflation factors (VIF; Fox & Monette 1992) so their effects can be distinguished.

Drivers are estimated by latent regression in the GRM (θ_i_ = x_i_′β + e_i_, with e_i_ ∼ N(0, σ^2^); Mislevy 1991; Adams, Wilson, & Wu 1997). Item parameters are held at their calibrated (linked) value and β and σ^2^ are estimated from item responses - integrating over each uncertain θ_i_ rather than using a point estimate. If no group comparisons or spatial covariates are part of the design, this can be estimated directly in a single fitting of the GRM in *mirt* (Chalmers, 2012). However, when these are present (Panel B, C), the calibration occurring beforehand is important for interpretability, and the latent regression portion should be run secondary to these updated parameterizations after initial GRM fitting. Here β will be expressed on a common scale. Linking uncertainty is not propagated. Refits can be done as per-year models (where each year is allowed its own σ^2^; β can be compared directly across groups with CIs), or as one pooled models with group x predictor interactions (which use a shared σ^2^ across all groups and test formally the group effect). Explanatory power can then be summarized as latent R^2^ = Var(x’β) / [ Var(x’β) + σ^2^].

#### 5.1 Drivers on Trentino Perspectives

We modelled drivers of perspectives in each year (Track A) for complete cases (respondents that gave all answers: n = 689, 728, 487). We considered the following drivers:

- *Demographics:* sex (male, female), age (18-24, 25-34, 35-54, 55-64, 65+), education level (university or equivalent, high school, middle school, primary school or none) and occupation (agriculture and livestock, tourism, and other).
- *Perceptions and experience:* perceived bear abundance (absent, rare, numerous), a damage perception index (first principal component [54.2% of variance] with item contributions of “damage to…”: crops (28.7%), livestock (28.2%), beehives (25.3%), and wildlife (17.7%)), awareness of compensation programs, and knowledge of a bear incident (in Trentino, elsewhere, none, don’t know).

All predictors had low collinearity (GVIF ≤ 1.40; GVIF^(1/(2·df)) ≤ 1.18 in every year). For items dropped from the index (e.g. ‘safety’, ‘punish’), and ‘projected bear population,’ we describe their Spearman correlation with perspective (EAP θ) and CIs (using Fieller SE; Fieller et al. 1957), along with other perceptions anticipated to have collinearity with perspective (bears as good environmental indicators, bears raising tourism interest, feeling informed on behaviors to take if encountering bears).

## RESULTS

On the common scale, western Trentino (the area of reintroduction) declined by 2.22 SD (SE 0.08; standardized mean difference *d* = -1.83) between 1997 and 2024. The decline followed a similar magnitude in the 2 steps despite large temporal difference: -1.04 SD from 1997 to 2003, and -1.18 SD from 2003 to 2024 (Figure 3a). Overall positive perspective fell from +0.91 θ to -0.14 θ to -1.32 θ while the spread narrowed (SD 1.53 to 1.05 to 0.79) showing convergence to more negative perspectives overall in the surveyed population rather than polarization. Eastern Trentino (divided by the A22 highway), where bears were absent in 2003 and very rare in 2024, declined by nearly the same amount (-1.22 SD; SE 0.04) from +0.08 θ to -1.14 θ) in 2003 and 2024, and province-wide perspectives fell by 1.21 SD (d = -1.37) (Figure 3).

**Figure 3.**
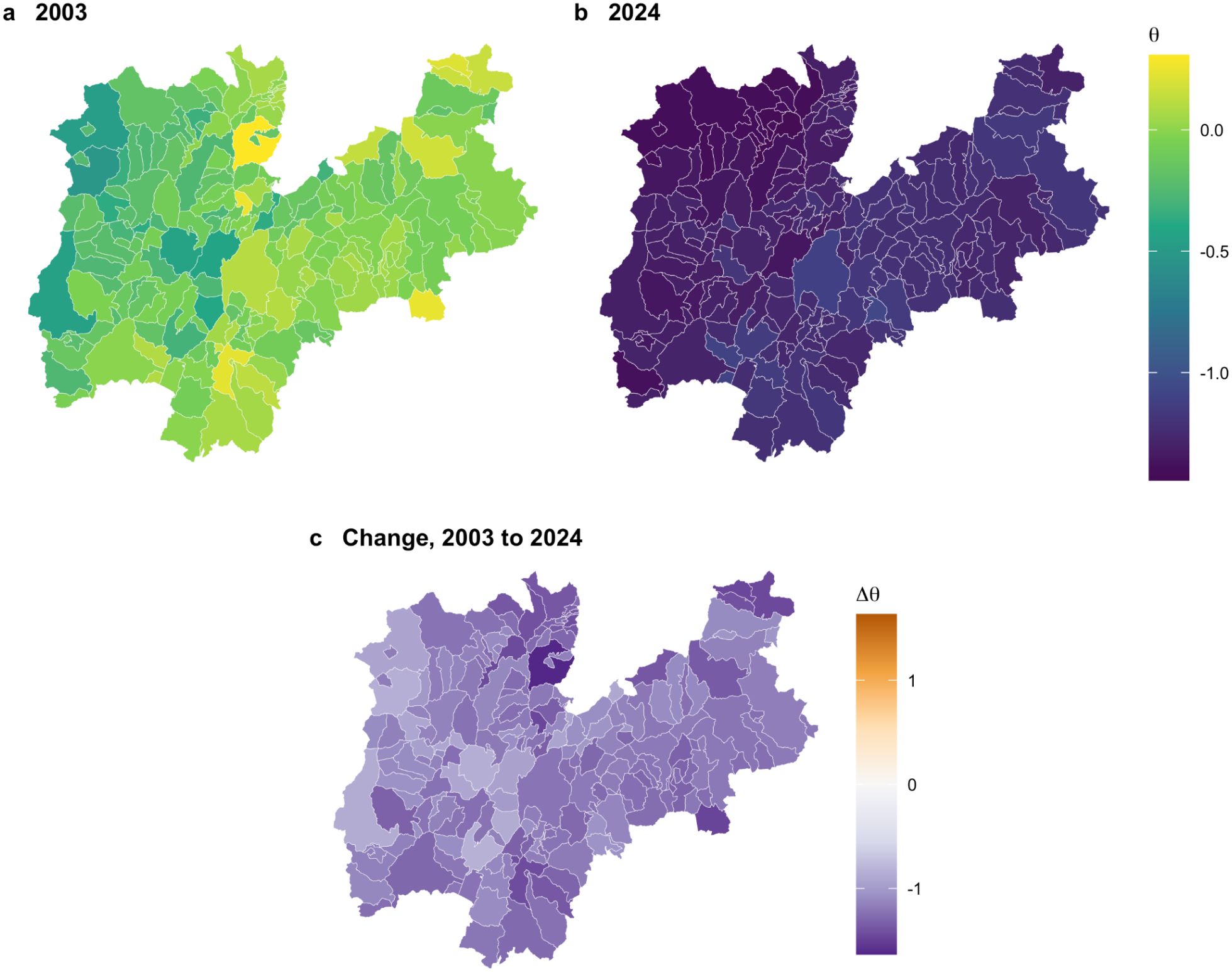
Smoothed municipal perspectives (θ; where higher is more positive) toward brown bears in (a) 2003 and (b) 2024, and (c) the change between them (2024 minus 2003; purple = decline). Values are BYM2 posterior means of municipal mean perspectives (θ, common scale, 2003 = N(0, 1)), weighted by the precision of each municipality’s estimate. Only part of the small between-municipality variation was spatially structured. The same goes for the decline itself.

**Figure 3.**
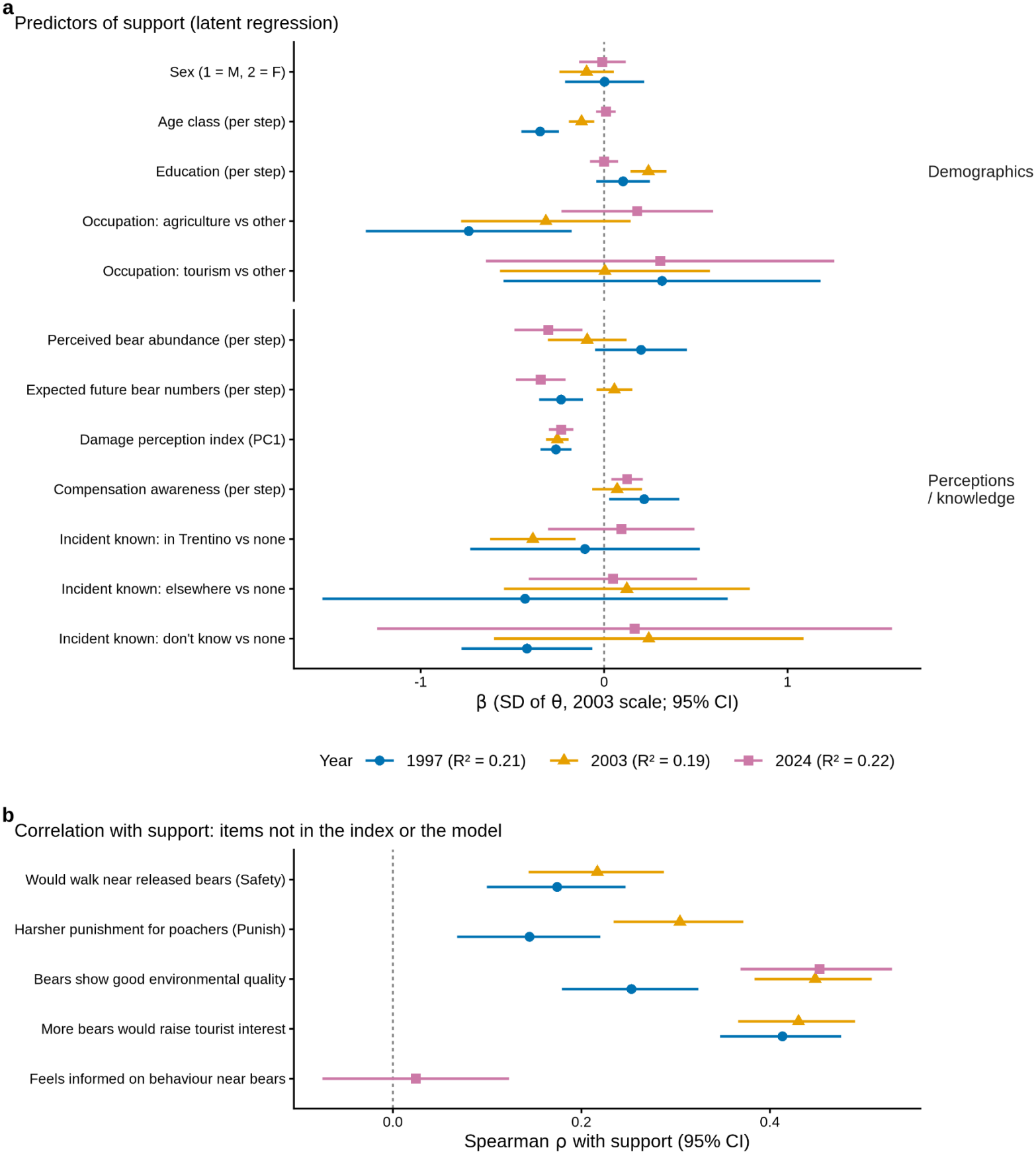
Drivers and correlates of perspectives in western Trentino. (a) Latent-regression coefficients (β, in SD of θ on the 2003 scale, 95% CI) for demographic and perception predictors, fitted per year with item parameters fixed at their linked values; legend values are each year’s latent R^2^ for the full model. (b) Spearman correlations (95% CI) between perspectives (EAP θ) and survey items not in the index or the model; items were not asked in every year. DK answers are excluded.

Items differed widely in how sharply they separated respondents once all three years were calibrated jointly [Table 2; SM5]. Anchor items have the same parameters in the years they link. ‘Referendum’ (a = 4.79) was the strongest discriminator overall and anchored 1997 to 2003 together with ‘Population change’ (1.45). ‘Release support’, asked only in 1997, discriminated weakly (1.81). ‘Life Ursus’ (3.67) and ‘Welcome’ (3.52) anchored 2003 to 2024 and were the strongest discriminators in 2024. ‘Removal’, asked only in 2024, discriminated moderately (1.85).

**Table 2.**
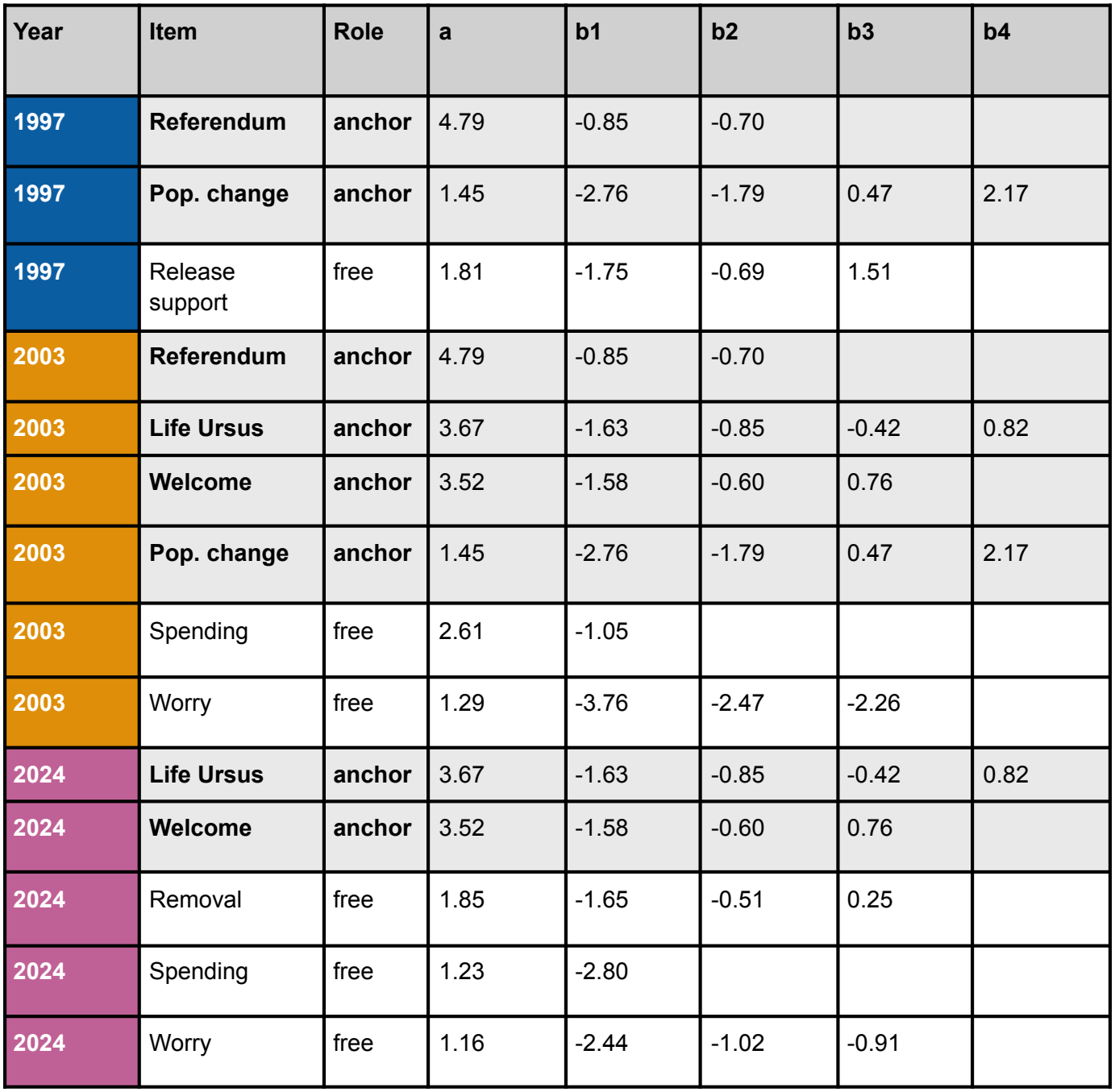
Linked GRM parameters on the common scale (2003 = N(0, 1)). Anchors (shaded, bold) are held equal across the linked years; freed items have year-specific parameters. 1997 values come from the 1997–2003 link; 2003 and 2024 values from the 2003–2024 link. a = discrimination; b1–b4 = category thresholds. See supplemental material figure

| **Year** | **Item** | **Role** | **a** | **b1** | **b2** | **b3** | **b4** |
|---|---|---|---|---|---|---|---|
| **1997** | **Referendum** | **anchor** | 4.79 | -0.85 | -0.70 |  |  |
| **1997** | **Pop. change** | **anchor** | 1.45 | -2.76 | -1.79 | 0.47 | 2.17 |
| **1997** | Release support | free | 1.81 | -1.75 | -0.69 | 1.51 |  |
| **2003** | **Referendum** | **anchor** | 4.79 | -0.85 | -0.70 |  |  |
| **2003** | **Life Ursus** | **anchor** | 3.67 | -1.63 | -0.85 | -0.42 | 0.82 |
| **2003** | **Welcome** | **anchor** | 3.52 | -1.58 | -0.60 | 0.76 |  |
| **2003** | **Pop. change** | **anchor** | 1.45 | -2.76 | -1.79 | 0.47 | 2.17 |
| **2003** | Spending | free | 2.61 | -1.05 |  |  |  |
| **2003** | Worry | free | 1.29 | -3.76 | -2.47 | -2.26 |  |
| **2024** | **Life Ursus** | **anchor** | 3.67 | -1.63 | -0.85 | -0.42 | 0.82 |
| **2024** | **Welcome** | **anchor** | 3.52 | -1.58 | -0.60 | 0.76 |  |
| **2024** | Removal | free | 1.85 | -1.65 | -0.51 | 0.25 |  |
| **2024** | Spending | free | 1.23 | -2.80 |  |  |  |
| **2024** | Worry | free | 1.16 | -2.44 | -1.02 | -0.91 |  |

The items freed between 2003 and 2024 changed in both strength and position: ‘Spending’ halved in discrimination (2.61, 1.23), and its only threshold fell from −1.05 to −2.80. By 2024 nearly all respondents supported public spending on bears regardless of their perspective, so the item no longer distinguished positive from negative respondents. ‘Worry’ discriminated weakly in both years (1.29, 1.16), but its thresholds rose by an average of 1.3 SD (b₁ −3.76, −2.44; b₂ −2.47, −1.02; b₃ −2.26, −0.91). In 2003 only respondents with the most negative perspectives reported worry. In 2024 its upper thresholds lay just above that year’s mean perspective (−1.21), so worry had become a typical response.

### Spatial Structure of Perspectives

Perspectives varied little between municipalities (ICC = 0.08 in 2003, 0.03 in 2024). Of this small between-area variation, the share that was spatially structured could not be estimated precisely (2003: φ = 0.36 [0.05, 0.80]; 2024: φ = 0.47, [0.07, 0.91]); the wide credible intervals indicate that spatial clustering of perspectives was at most weak (Figure 3). The decline in positive perspectives showed no spatial structure: neighbouring municipalities did not decline more alike than distant ones (Moran’s I = −0.05, p = 0.81; BYM2 φ = 0.20 [0.005, 0.74]).

Perspectives were not associated with bear density once spatial autocorrelation was accounted for (2003: r = −0.15, effective n = 15, p = 0.61; 2024: r = −0.38, effective n = 9, p = 0.33). Adding density to the BYM2 as a fixed effect gave a weak negative tendency in 2003 (β = −0.05 SD θ per SD of density [−0.15, 0.05]; probability of direction = 0.86) and less clear direction in 2024 (β = −0.02 [−0.10, 0.07]; probability of direction = 0.70). The decline was mostly spatially unrelated to bear density (r = −0.04, p = 0.91) or to its change between years (r = −0.02, p = 0.94). Because perspectives showed no meaningful spatial structure, we left spatial covariates as descriptions in this stage rather than having them enter the regression model.

Perceived damage showed similarly weak spatial structure (2003: φ = 0.25 [0.01, 0.81]; 2024: φ = 0.20 [0.01, 0.73] ) but rose almost uniformly across the province (Figure SM6). Municipalities that perceived more damage were not more likely to have any confirmed damage claim (2001–03: 19 of 149 municipalities with claims, odds ratio per SD of perceived damage 1.39 [0.80, 2.45]; 2022–24: 84 of 138, OR 1.22 [0.87, 1.72]). Among municipalities with claims, claim rates were higher where perceived damage was higher (rate ratios 2.04 [1.26, 3.29], and 2.20 [1.37, 3.52]), but with residual spatial autocorrelation these intervals are too narrow. The province-wide rise in perceived damage therefore far exceeded any local link to confirmed claims. Perceived abundance of the bear population, however, did spatially track the bear density increase: the BYM2-smoothed share correlated with density most strongly in 2024 (r = 0.72, ESS = 11, p = 0.014), with weaker correlation in 2003 (r = 0.43, p = 0.08), with municipalities outside the density surface set to zero.

### Drivers of perspectives

Older respondents had more negative perspectives per age class in 1997 (−0.35 [−0.45, −0.25]) and 2003 (−0.12 [−0.19, −0.05]), but not in 2024 (+0.01 [−0.04, 0.06]). Farmers had more negative perspectives only in 1997 (−0.74 [−1.30, −0.18]), with less certain effects in 2003 (−0.32 [−0.78, 0.15]). Tourism-based occupations did not give significant signals for perspective difference in any year. Education was positive in 2003 (+0.24 [0.14, 0.34]), with less precise effects in 1997 (+0.10 [−0.04, 0.25]) and none in 2024 (0.00 [−0.08, 0.08]). Sex gave almost no effect in all years.

The most consistent driver was perception of damage, where each unit increase in the damage-perception index lowered perspectives by 0.26 in 1997 ([−0.35, −0.18]) and 2003 ([−0.32, −0.19]) and 0.23 in 2024 ([−0.30, −0.17]). Respondents who expected bears to increase had less positive perspectives in 1997 (β = −0.23 [−0.35, −0.12]) and 2024 (−0.35 [−0.48, −0.21]), but not in 2003 (+0.06 [−0.04, 0.15]). The current perception of bear abundance increased negative perspectives only in 2024 (−0.30 [−0.49, −0.12]), with little effect in 2003 (−0.09 [−0.31, 0.12]) and an uncertain positive effect in 1997 (+0.20 [−0.05, 0.45]). Awareness of compensation programs raised positive perspectives in 1997 (+0.22 [0.03, 0.41]) and 2024 (+0.13 [0.04, 0.21]), with an uncertain but positive effect in 2003 (+0.07 [−0.07, 0.21]). Knowing of a bear incident in Trentino increased negative perspectives in 2003 (−0.39 [−0.62, −0.16]) but not in other years, while in 1997 not knowing (as opposed to confidently asserting none) about an incident in Trentino or elsewhere appeared to drive negative perspectives (−0.42 [−0.78, −0.06]).

Together, demographic- and perception-based items explained about a fifth of the variance in latent perspectives in every year (latent R^2^ = 0.21 in 1997, 0.19 in 2003 and 0.22 in 2024), but the balance between them shifted. Demographics alone explained 0.12 in 1997 and 0.09 in 2003 but only 0.005 in 2024, while perceptions explained 0.10 in 1997 and 2003 and rose to 0.22 in 2024.

Of the items not used as predictors, the expectation that more bears would raise tourist interest and the belief that bears indicate good environmental quality correlated most strongly with perspectives (tourism: Spearman ρ = 0.41 [0.35, 0.48] in 1997 and 0.43 [0.37, 0.49] in 2003; environmental quality: 0.25 [0.18, 0.32] in 1997, 0.45 [0.38, 0.51] in 2003 and 0.45 [0.37, 0.53] in 2024). Weaker positive correlations were found for willingness to walk in areas with released bears (’safety’; 0.17 [0.10, 0.25] in 1997, 0.22 [0.14, 0.29] in 2003) and support for harsher punishment of poachers (’punish’; 0.15 [0.07, 0.22], 0.30 [0.23, 0.37]). Feeling informed about how to behave near bears was unrelated to perspectives in 2024 (ρ = 0.02 [−0.08, 0.12]) [Figure 3b].

## DISCUSSION

Over 27 years spanning the reintroduction of brown bears to the Italian Alps, positive perspectives toward bears declined by more than two standard deviations and converged, yet showed almost no spatial structure or strong relation to bear density. Contrary to our expectation that perspectives would follow local gradients of conflict (H1), the decline was province-wide. Among individual-level drivers (H2), perceived damage was consistently the strongest, while the explanatory power of demographics disappeared.

Records of human attitudes and acceptance towards wildlife are not always designed as long-term records. While this is a measurement problem, it is not a reason to discard the data entirely where no alternatives for data capturing past attitudes exist. Our workflow addresses how this data can still be used when accounting for uncertainty, while also accounting for weakness commonly identified in quantitative human dimensions of wildlife (HDW) research (Bruskotter et al. 2015; Whitehouse-Tedd et al. 2021; Metcalf et al. 2025) as follows. We selected candidate items by expert review and tested for dimensionality by parallel analysis rather than the eigenvalue-greater-than-one rule commonly applied. We screened items on their loadings, and refitted each survey year separately so the scale was validated within the sample rather than assumed from an earlier one. The graded response model (GRM) adds to the indicator of a latent value with item information (discrimination: how items are weighted, and thresholds) and a standard error for each respondent across the scale. Differential item functioning (DIF) tests then quantified how much items varied across years and allowed anchor items, via concurrent calibration, to place surveys on a common scale to track changes across time through standardization on a reference year. Items changing meaning outside of the anchors became meaningful information rather than noise. BYM2 smoothing then weights municipalities means by their precision, while ICC and φ together showed how much variation was spatially structured. Borrowed from disease modeling, though it cannot give the source of spatial variation, it may be used to target further identification of disease spread (e.g. Ward et al. 2023); similarly, when used in a HDW framework this can give inference on potential ‘social contagions’ (Christakis & Fowler, 2013). Drivers of θ can be estimated with latent regression, with β values comparable across groups (years) having been estimated after linking, and items not used for predictor variables can be described with correlation. Legacy data cannot be changed for optimizing survey design through standard efforts (e.g. pretesting, test-retest reliability, response rates, etc.). Despite these limitations, it still provides an opportunity to assess captures of sentiment at times that cannot otherwise be accessed; we hope this workflow can aid in the quantification of these things with adequate acknowledgement to uncertainty. We stress that this workflow is a simplification of the overarching themes and decisions made when using GRMs, and that each individual dataset requires further consideration of appropriate parameterizations and tests specific to their data.

The construct that we measured, which we called “perspective,” represents a shared dimension of attitudes towards bears x acceptance of bear presence, where respondents note attitudinal items with support of their reintroduction project, how welcome the bear is in the region, and their worry about the animal being around, and acceptance items of how much they believe the population should increase/decrease, how they would vote in a referendum allowing their release/stay, whether public spending should go towards bear-related phenomenon, and whether they support the removal (euthanasia) of bears deemed “problematic.” Perspectives as measured here then runs on the diagonal from opposition to advocacy as described in the framework of Metcalf et al. (2025), as a single dimension that cannot identify conditional supporters.

In western Trentino, perspectives declined by 2.22 SD between 1997 and 2024, in two steps of similar size despite their temporal distance (-1.04 in the first 6 years, -1.18 in the following 11 years). Perspectives also converged: its SD narrowed from 1.53 to 1.05 to 0.79. The mean shift corresponds to d = −1.83, so the average 2024 respondent had a more negative perspective than about 93% of 1997 and about 87% of 2003 respondents. Items also moved between years. DIF was present in all shared items; we anchored on the items with the least DIF so the common scale is identified, accepting that some residual DIF remains in the anchors. The uncertainty in linking is not propagated so results are interpreted with caution. For freed items between 2003 and 2024, ‘worry’ thresholds rose 1.3 SD while discrimination moved little. At any given perspective, respondents now reported more worry. Spending’s discrimination in contrast, halved, while its threshold fell by 1.75 SD (from −1.05 to −2.80). People more easily supported public spending towards bears and it no longer strongly separated positive from negative perspectives. This is a good example of how differing underlying values may give the same answer to a question for different reasons: we postulate that while supportive respondents wish to see spending for increased coexistence and habitat measures, unsupportive respondents wish to see increased spending for removals, etc. The ‘removal’ index item of 2024 became the strongest indicator of that year’s freed items. The movement of an attitude while an acceptance item lost its ability to discriminate suggest that these axes may be separating, and testing in future surveys may be worthwhile.

The 1997 estimates are the least certain given the few index items. Importantly, its questions contained mostly hypothetical situations as far as the respondents were concerned where a reintroduction was not yet confirmed, and many were likely unaware of the elusive remaining bears of the remnant population (Zeni 2016). Its median SE (0.73) was 2x that of the other years, and with ‘referendum’ driving most of the discrimination (4.79), though its thresholds (−0.85, −0.70) lie far below the 1997 mean (+0.91), so it carries little information for most 1997 respondents; this contributes to the larger SEs.

We predicted that perspectives would be (i) spatially uniform before and just after the reintroduction, and (ii) spatially structured by 2024, with more negative perspectives in areas of high conflict and more positive perspectives persisting in the historical core. Prediction (i) could be tested only for 2003, as 1997 lacked province-wide coverage. It was largely met: spatial structure was weak, with only a weak negative tendency with bear density (probability of direction = 0.86). Prediction (ii) was not strongly supported, and instead a weak signal indicating a negative relationship with bear presence and perspective spatially was stronger in 2003 than in 2024. Municipalities varied little between each other to begin with (ICC = 0.08, 0.03), leaving little variation to estimate spatial structure with precision (φ = 0.36 and 0.47, with credible intervals spanning most of the 0-1 range). When assessing the difference in perspective, we also found no spatial structure (φ = 0.20 [0.005–0.74]). The east/west difference was small (-1.32 vs. -1.14 in 2024) and thus proximity-based accounts of conflict do not explain the pattern of decline as expected from other LC studies (Karlsson & Sjöström 2007). Spatially-relevant perceptions behaved differently from each other where perceived abundance did track bear density (r=0.72 in 2024, 0.43 in 2003), while perceived damage rose almost uniformly through the province in both years and was not associated with whether the municipality had any confirmed claims (although among municipalities with claims, claim rates were higher where perceived damage was higher (rate ratios ≈ 2, intervals too narrow given residual autocorrelation)). This may be due to underreporting of claims and over-attributing damages to bears that may instead be caused by wolves or other phenomenon, but the homogeneity suggests some other underlying cause.

Municipalities may be too coarse a unit to detect neighbourhood effects. Both the individual scores (EAP shrinkage) and the BYM2 area means (shrinkage of small municipalities toward their neighbours) flatten contrasts between areas. Conflict and the historical core also overlap in western Trentino, so the two parts of prediction (ii) cannot be cleanly separated at this scale.

Province-wide declines such as this point to unmeasured drivers that act on everyone at once. Our results remain uncertain as municipalities may be too coarse a unit to measure neighboring effects, particularly in small sample sizes within groups, where smoothing becomes necessary for population trends, but inflates shrinkage of individual scores. However, media coverage can act as a vector of a ‘social contagions’ that spread unencumbered by physical barriers. We consider this a plausible explanation of homogeneous decline, particularly after widespread discussion online, in political platforms, and documentaries, following the 2023 human fatality. However our data does not measure these mechanisms.

Drivers of perspective (H2) changed over time more than we expected. While about a fifth of variance was explained by our predictors in each year, the proportions belonging to demographics versus perceptions shifted, with demographics falling slightly before a steep decrease (0.12, 0.09, 0.005), and perceptions holding constant before a sharp increase (0.10, 0.10, 0.22). This does however track where in hypothetical and early stages of living with LC, perspective tracks value orientations, but lived negative experiences, even when indirect, can greatly reduce acceptance (Hobson et al. 2023). Expecting the bear population to grow increased negative perspective before release (β = −0.23) when the question was in the framework of what would happen without intervention - indicating a lower knowledge of the species given that increasing was highly improbable at that stage (hence the need for the reintroduction),and again in 2024 (−0.35) when the province may have reached a ‘cultural carrying capacity’ (Minnis & Peyton 1995) for bears, where perceived abundance lowered positive perspectives in 2024 (−0.30).

The most stable driver of perspective was perceptions of damage (-0.26, -0.26, -0.23), despite its apparent decoupling with confirmed damage claims. Other studies have found that with carnivores, it is often the idea of damage more than its incidence that can drive attitudinal measures (Kansky, Kidd & Knight 2014). Knowledge of incidents was not a strong predictor, which we presume is related to the majority of respondents knowing of incidents regardless of perspective. Compensation awareness was modestly associated with more positive perspectives in 1997 (+0.22) and 2024 (+0.13) but respondents with positive perspectives may simply be more likely to know about such schemes, and the way that residents interact with compensation schemes can vary greatly (Ravenelle & Nyhus 2017). With a narrowing spread of perspective in every year, every association weakened as positive respondents were too few to give strong inference on what drives one to have a positive versus negative perspective. Additionally, causal direction is not identified: negative perspectives may themselves heighten effects on perceptions such as perceived damage.

Believing that bears indicate good environmental quality, and expecting them to attract tourists, were the strongest positive correlates of positive perspectives. Feeling informed about how to behave around bears was unrelated to it (ρ = 0.02), which suggests that information campaigns alone are unlikely to restore positive perspectives (Dietsch et al. 2018). Thus, we agree with Hobson et al. (2023) that not only reducing negative experiences themselves, but also how negative experiences are perceived is key to increasing coexistence, particularly if paired with positive experiences. With worry being a prominent expression in the more recent respondents, this seems a particularly pertinent aspect to address in the Trentino population. The same province-wide channels that likely drove support down could potentially be used to raise it.

Our workflow applies to any legacy or third-party survey data, though it would be strengthened by deployments of surveys designed to capture the aspects that increased uncertainty in our results: robust items separating attitude and acceptability measures, with anchor items that keep identical wording and structure across time, and spatial units measured at the finest scale possible. These data can be applied not only in understanding HDW, but in understanding how wildlife species perceive or interact with these measures- strengthening the need to increase precision where possible, but report what is available (with uncertainty) otherwise.

## ACKNOWLEDGEMENTS

Acknowledgement. AC and FC partially contributed to this work under the support of NBFC to Fondazione Edmund Mach, funded by the Italian Ministry of University and Research, PNRR, Missione 4 Componente 2, “Dalla ricerca all’Impresa”, Investimento 1.4, D.D. 1034 17/06/2022, Project CN00000033, CUPD43C22001280006. SS contributed to this work through a doctoral positions with scholarships according to the Ministerial Decree no. 117/2023, within the Italian National Recovery and Resilience Plan (NRRP), in the frame of Mission 4, component 2 “From Research to Business”; Investment 3.3 “Introduction of innovative doctorates that respond to the innovation needs of businesses and promote the recruitment of researchers by the companies”, CUP: E66E23000280008, and with World Wildlife Fund - Deutschland.

## SUPPLEMENTAL MATERIAL

**Supplemental Table 1.**
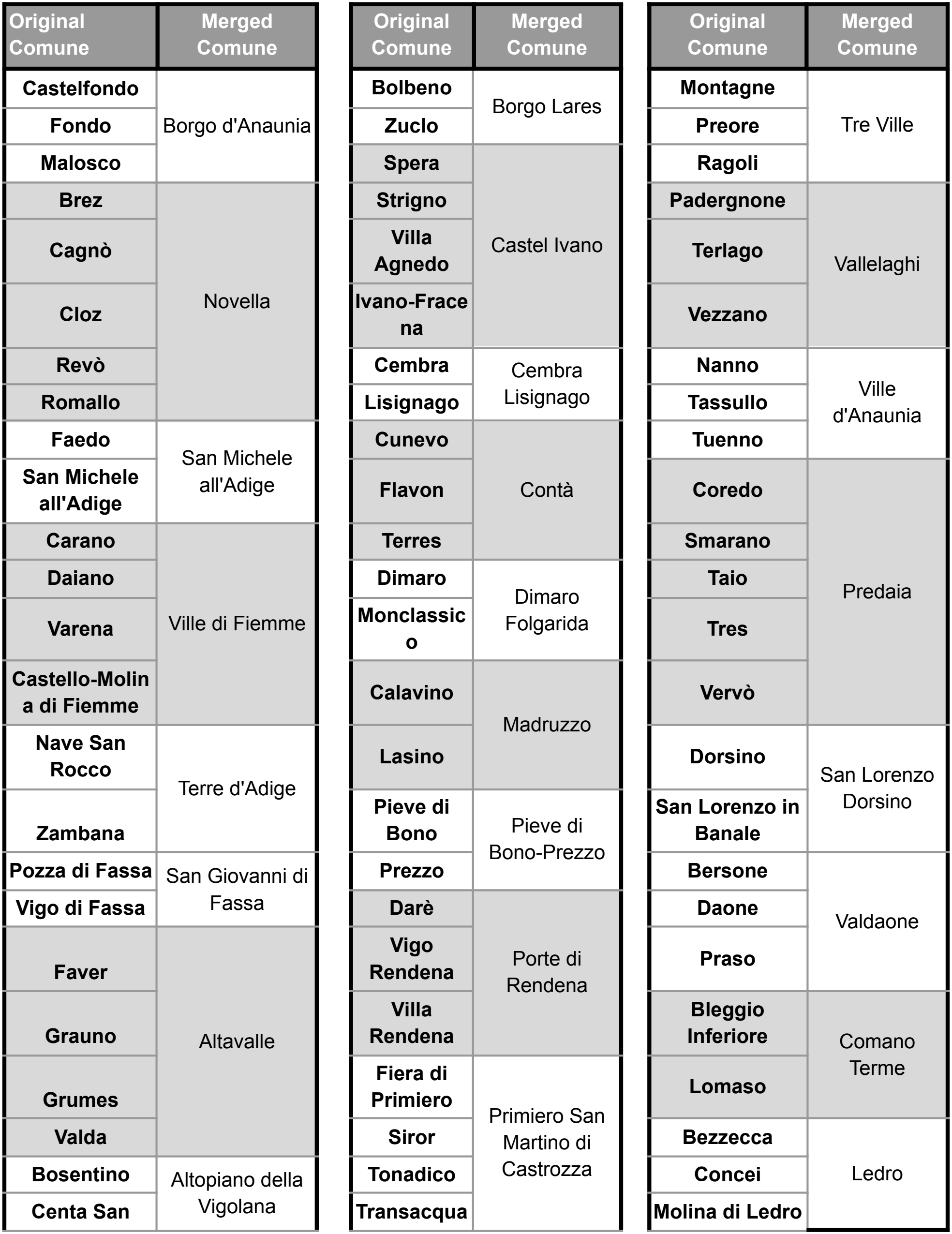
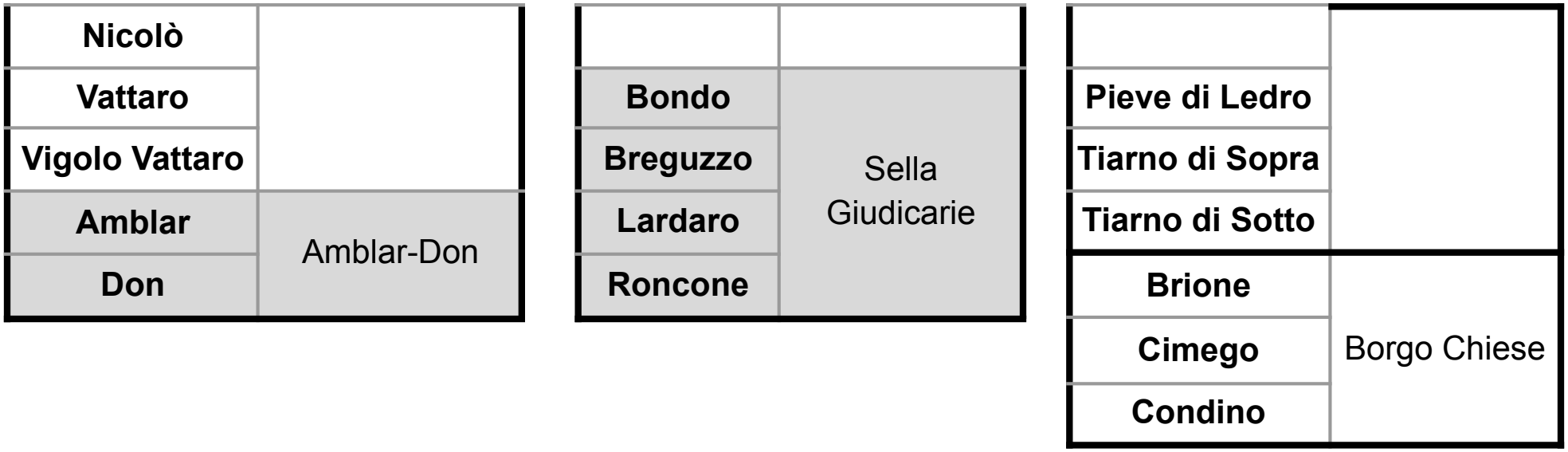
Municipality (comune) merges [occuring from 2010-2020] in Trentino.

| **Original Comune** | **Merged Comune** | **Original Comune** | **Merged Comune** | **Original Comune** | **Merged Comune** |
|---|---|---|---|---|---|
| **Castelfondo** | Borgo d'Anaunia | **Bolbeno** | Borgo Lares | **Montagne** | Tre Ville |
| **Fondo** |  | **Zuclo** |  | **Preore** |  |
| **Malosco** |  | **Spera** | Castel Ivano | **Ragoli** |  |
| **Brez** | Novella | **Strigno** |  | **Padergnone** | Vallelaghi |
| **Cagnò** |  | **Villa Agnedo** |  | **Terlago** |  |
| **Cloz** |  | **Ivano-Fracena** |  | **Vezzano** |  |
| **Revò** |  | **Cembra** | Cembra Lisignago | **Nanno** | Ville d'Anaunia |
| **Romallo** |  | **Lisignago** |  | **Tassullo** |  |
| **Faedo** | San Michele all'Adige | **Cunevo** | Contà | **Tuenno** |  |
| **San Michele all'Adige** |  | **Flavon** |  | **Coredo** | Predaia |
| **Carano** | Ville di Fiemme | **Terres** |  | **Smarano** |  |
| **Daiano** |  | **Dimaro** | Dimaro Folgarida | **Taio** |  |
| **Varena** |  | **Monclassico** |  | **Tres** |  |
| **Castello-Molina di Fiemme** |  | **Calavino** | Madruzzo | **Vervò** |  |
| **Nave San Rocco** | Terre d'Adige | **Lasino** |  | **Dorsino** | San Lorenzo Dorsino |
| **Zambana** |  | **Pieve di Bono** | Pieve di Bono-Prezzo | **San Lorenzo in Banale** |  |
| **Pozza di Fassa** | San Giovanni di Fassa | **Prezzo** |  | **Bersone** | Valdaone |
| **Vigo di Fassa** |  | **Darè** | Porte di Rendena | **Daone** |  |
| **Faver** | Altavalle | **Vigo Rendena** |  | **Praso** |  |
| **Grauno** |  | **Villa Rendena** |  | **Bleggio Inferiore** | Comano Terme |
| **Grumes** |  | **Fiera di Primiero** | Primiero San Martino di Castrozza | **Lomaso** |  |
| **Valda** |  | **Siror** |  | **Bezzecca** | Ledro |
| **Bosentino** | Altopiano della Vigolana | **Tonadico** |  | **Concei** |  |
| **Centa San Nicolò** |  | **Transacqua** |  | **Molina di Ledro** |  |
| **Vattaro** |  | **Bondo** | Sella Giudicarie | **Pieve di Ledro** |  |
| **Vigolo Vattaro** |  | **Breguzzo** |  | **Tiarno di Sopra** |  |
| **Amblar** | Amblar-Don | **Lardaro** |  | **Tiarno di Sotto** |  |
| **Don** |  | **Roncone** |  | **Brione** | Borgo Chiese |
|  |  |  |  | **Cimego** |  |
|  |  |  |  | **Condino** |  |

**Supplemental Table 2.** Proportion of answers codes as NA. NAs were coded when no answer, “I don’t know”, or “other answer,” were present. In sensitivity analysis of treating NAs as a mid-point value instead, mean perspective estimates differed by less than 0.03 across years under both treatments- DK handling was therefore immaterial for this item.

|  | **1997 (Trentino only, N = 738)** |  |  |  |  | **2003 (full province, N = 2,000)** |  |  |  |  | **2024 (full province, N = 1,200)** |  |  |  |  |
| **Item** | **n** | **NA** | **NA %** | **Mean** | **SD** | **n** | **NA** | **NA %** | **Mean** | **SD** | **n** | **NA** | **NA %** | **Mean** | **SD** |
|---|---|---|---|---|---|---|---|---|---|---|---|---|---|---|---|
| **popchange** | 710 | 28 | 3.8% | 0.732 | 0.216 | 1956 | 44 | 2.2% | 0.543 | 0.227 | — | — | — | — | — |
| **release** | 687 | 51 | 6.9% | 0.736 | 0.304 | — | — | — | — | — | — | — | — | — | — |
| **welcome** | — | — | — | — | — | 1907 | 93 | 4.7% | 0.694 | 0.279 | 1158 | 42 | 3.5% | 0.399 | 0.307 |
| **safety** | 719 | 19 | 2.6% | 0.405 | 0.293 | 1981 | 19 | 0.9% | 0.326 | 0.232 | — | — | — | — | — |
| **worry** | — | — | — | — | — | 2000 | 0 | 0.0% | 0.932 | 0.221 | 1200 | 0 | 0.0% | 0.528 | 0.427 |
| **spending** | — | — | — | — | — | 1923 | 77 | 3.9% | 0.814 | 0.389 | 1117 | 83 | 6.9% | 0.846 | 0.361 |
| **referendum** | 696 | 42 | 5.7% | 0.812 | 0.383 | 1931 | 69 | 3.5% | 0.81 | 0.383 | — | — | — | — | — |
| **ursus** | — | — | — | — | — | 1983 | 17 | 0.8% | 0.652 | 0.303 | 1157 | 43 | 3.6% | 0.297 | 0.266 |
| **punish** | 686 | 52 | 7.0% | 0.618 | 0.247 | 1964 | 36 | 1.8% | 0.625 | 0.258 | — | — | — | — | — |
| **removal** | — | — | — | — | — | — | — | — | — | — | 1143 | 57 | 4.8% | 0.325 | 0.345 |

**Supplemental Material 3.**
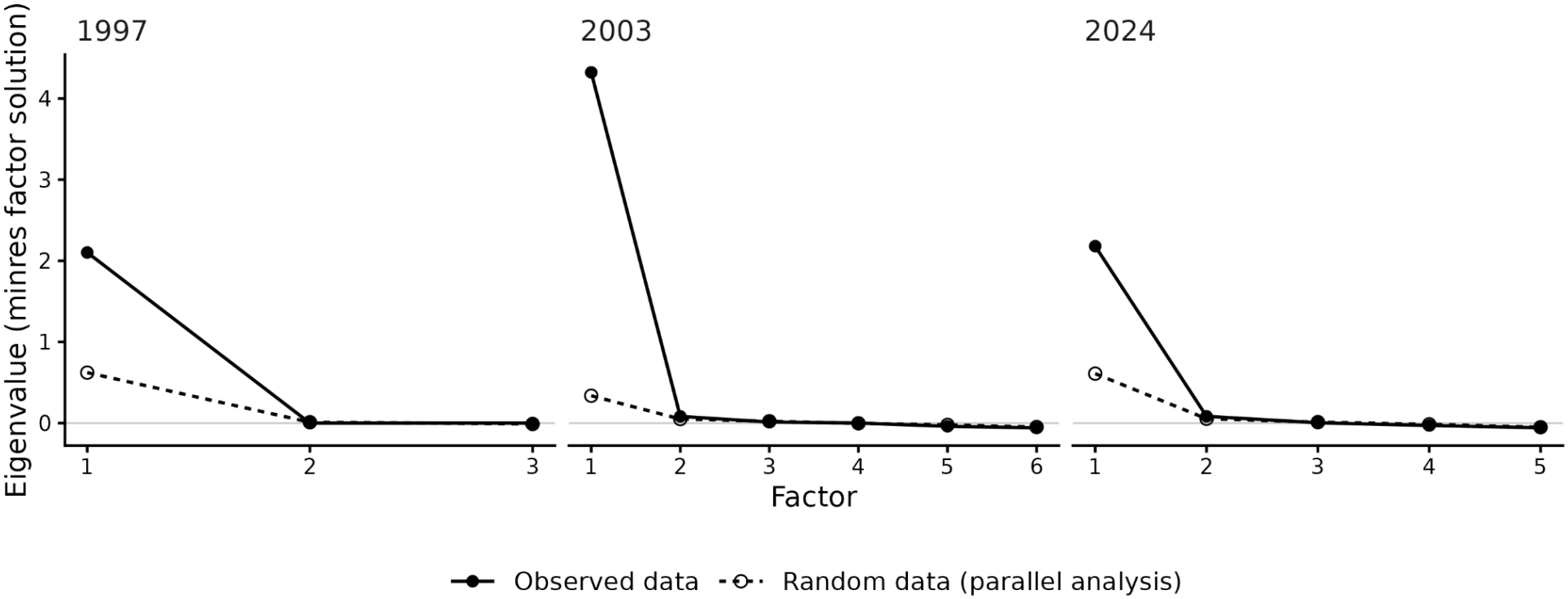
Parallel analysis per wave. 1997 supports only one factor. 2003 and 2024 weakly support a 2nd factor but neither would be interpretable with items loading almost entirely on the first factor in 2003, and in 2024 the 2 factors correlate at 0.84. We retained one factor for interpretability.

**Supplemental Material 4.** Table of factor loadings per item per year; loadings <0.30 were dropped from the index.

| **Year** | **Item** | **Loading (1F)** |
|---|---|---|
| 1997 | popchange | 0.598 |
| 1997 | release_support | 0.875 |
| 1997 | referendum | 0.943 |
| 1997 | safety | 0.281 |
| 1997 | punish | 0.184 |
| 2003 | popchange | 0.770 |
| 2003 | welcome | 0.886 |
| 2003 | worry | 0.578 |
| 2003 | spending | 0.876 |
| 2003 | referendum | 1.005 |
| 2003 | ursus | 0.902 |
| 2003 | safety | 0.284 |
| 2003 | punish | 0.377 |
| 2024 | welcome | 0.914 |
| 2024 | worry | 0.444 |
| 2024 | spending | 0.445 |
| 2024 | ursus | 0.763 |
| 2024 | removal | 0.606 |

**Supplemental Material 5.**
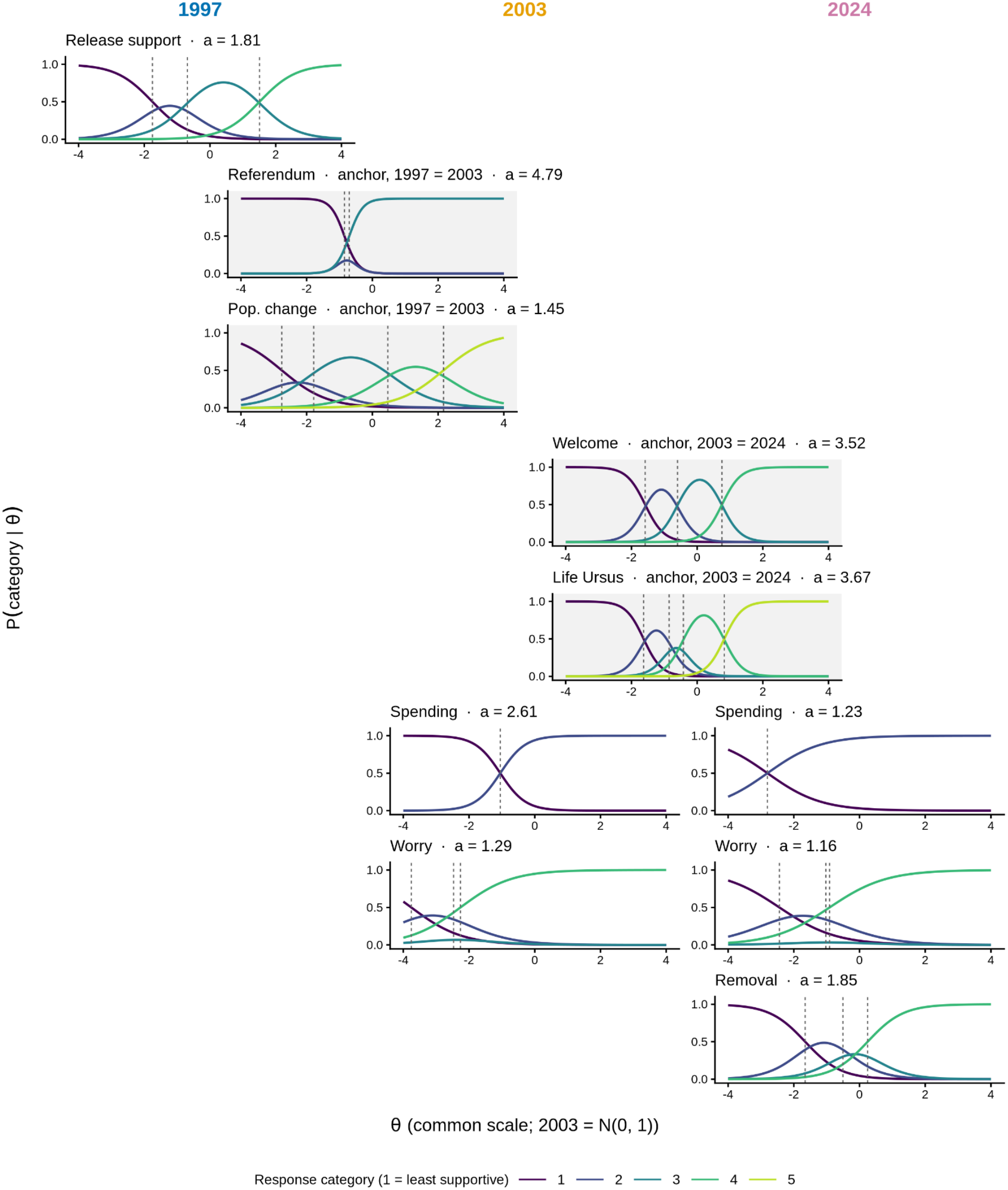
Category response curves for each perspectives item on the common scale, from the joint GRM calibration. Under normality, d = −1.83 means only about 10% of 2024 respondents would be more positive than the average 1997 respondent. Each curve gives the probability of choosing a response category at a given perspective (θ), from 1 (most negative) to the most positive category. Dashed vertical lines mark the thresholds (b): the θ above which a respondent becomes more likely to answer above that category than at or below it. Panel titles give each item’s discrimination (a). Anchor items (grey panels) have parameters held equal across the years they link, and are drawn once, between those years. Items without anchoring have their own parameters in each year.

**Supplemental Material 6.**
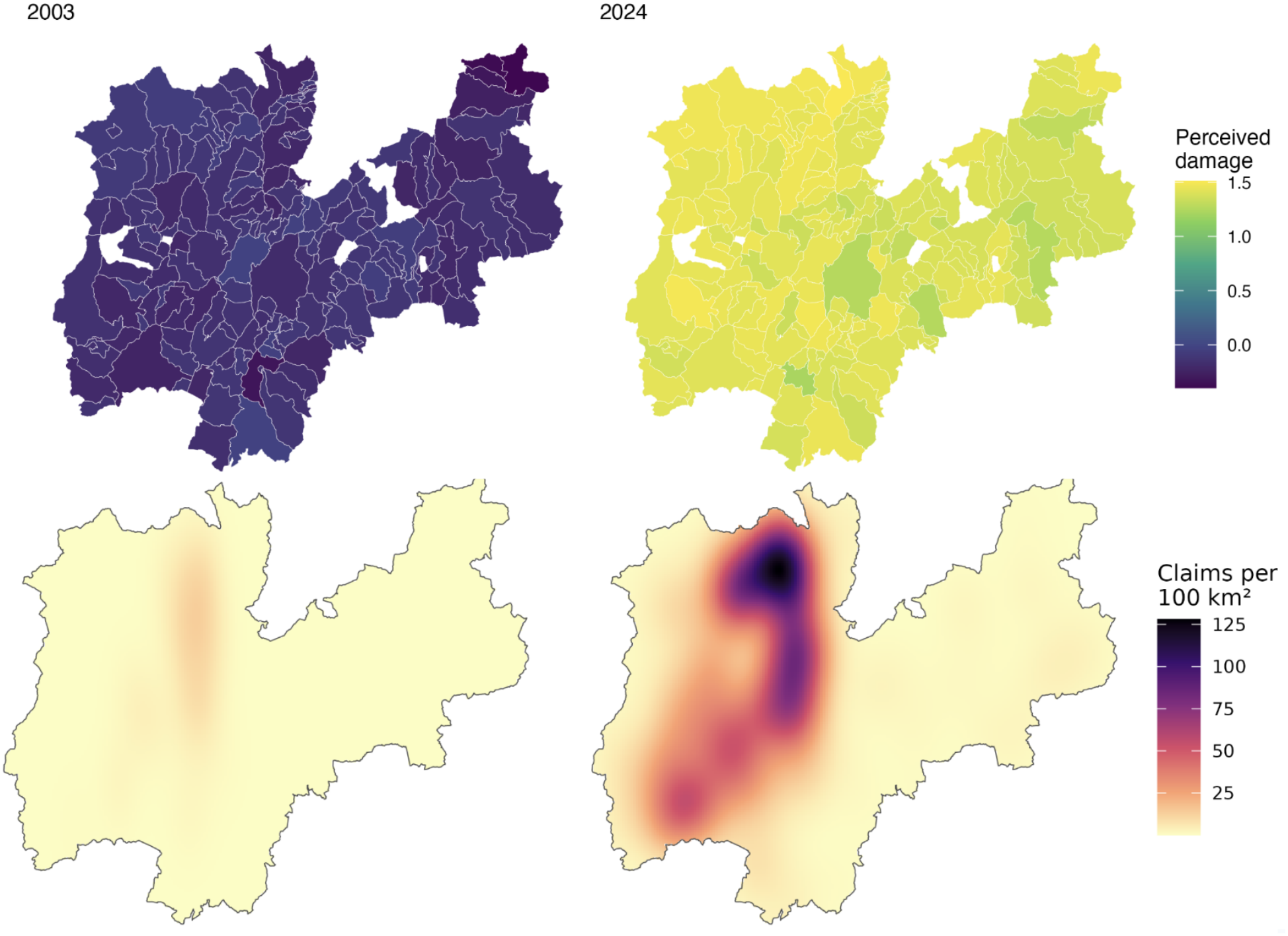
Perceived versus confirmed bear damage in Trentino. The top row shows perceived damage by municipality in 2003 and 2024, as BYM2 posterior means of the damage-perception index (the first principal component of four items on damage to crops, livestock, beehives and wildlife; higher values mean more perceived damage), on a common colour scale. The bottom row shows the density of confirmed compensation claims for bear damage in the three years up to each survey, 2001–03 (n = 64) and 2022–24 (n = 1,109), estimated by Gaussian kernel density and expressed as claims per 100 km^2^ on a common scale. Perceived damage rose almost uniformly across the province, while confirmed claims stayed concentrated in the western bear range. Municipalities experiencing more damage were not more likely to have higher perceptions than municipalities with less. Spatial structure in variance of perceived damage was not meaningful.

